# Rivenprost, a Selective EP4 Receptor Agonist, Promotes Osteogenic Differentiation of Human Dental Pulp Stem Cells: Influence of a Collagen Membrane

**DOI:** 10.64898/2026.11.29.770047

**Authors:** Maria-Camila Bastidas-Gomez, Zita C. Bendahan, Lina M. Escobar, Carolina Coronel-Ruiz, Natalia Varón-Bogotá, Alexander Perez-Mancipe, Jaime E. Castellanos

## Abstract

**Introduction:** Selective activation of the prostaglandin E2 (PGE2) receptor EP4 is anabolic in bone, but its effect on human dental pulp stem cells (hDPSCs) is unknown.

**Objective:** To evaluate the effect of the EP4 agonist Rivenprost (ONO-4819) on the proliferation and osteoblastic differentiation of hDPSCs cultured in monolayer and on a collagen membrane, compared with PGE2.

**Methodology:** hDPSCs were isolated from premolars and characterized by flow cytometry, and the 50% cytotoxic concentration (CC50) of each compound was determined. Cells were treated with Rivenprost or PGE2 (1 µM and 1 nM) for 3 and 7 days in monolayer and on a porcine pericardium collagen membrane; osteoinduction medium (OIM) was the positive control. Proliferation, alkaline phosphatase (ALP) activity, mineralization (alizarin red, von Kossa), gene expression of RUNX2, osteocalcin (OCN), osterix (OSX), osteopontin and type I collagen (RT-qPCR), RUNX2, OCN, OSX and IBSP protein (immunofluorescence, Western blot) and cell morphology on the membrane (scanning electron microscopy, SEM) were evaluated.

**Results:** The CC50 was 1.6 mM for PGE2 and 25 µM for Rivenprost. In monolayer, both compounds transiently increased cell number on day 3. Rivenprost increased ALP activity on day 3, and all treatments increased alizarin red staining. On day 7 in monolayer, Rivenprost increased RUNX2 more than 150-fold and OCN about 200-fold, exceeding PGE2 and OIM, whereas OSX responded mainly to OIM. RUNX2 protein was more intense with Rivenprost. On SEM, Rivenprost-treated cells showed long dendrite-like filopodia, and cells treated with 1 nM PGE2 showed bleb-like surface protrusions.

**Conclusions:** Rivenprost induced osteoblastic differentiation of hDPSCs more strongly than PGE2, increasing ALP activity and RUNX2 and OCN expression at concentrations as low as 1 nM, with comparable mineralization. The collagen membrane supported cell adhesion, where Rivenprost 1 nM produced the highest ALP activity and type I collagen expression.

## Introduction

Bone loss caused by tooth extraction, periodontal disease, trauma, or systemic conditions limits the rehabilitation options in the oral cavity and can compromise implant placement and integration.^1^ Autologous grafts are limited in availability, and synthetic and xenogeneic substitutes give variable biological results, which has driven bone tissue engineering strategies that combine cells, scaffolds, and bioactive molecules.^1^ Human dental pulp stem cells (hDPSCs) are an attractive cell source for these strategies because they are easily obtained from extracted teeth, proliferate extensively, and differentiate into osteoblast-like cells.^2,3^

Prostaglandin E2 (PGE2), the main cyclooxygenase product of arachidonic acid, regulates bone metabolism through four G protein-coupled receptors (EP1–EP4). PGE2 binds all four with nanomolar or subnanomolar affinity^4^ and therefore activates divergent pathways: Gq/Ca2+ through EP1, Gs/cAMP through EP2 and EP4, and Gi through EP3. As a result, it stimulates both bone formation and bone resorption.^5^ Its effect on mesenchymal stem cells depends on cell type, concentration, and exposure time. PGE2 maintains the self-renewal of adult human mesenchymal stem cells through EP2^6^, but reduces osteogenic differentiation of human mesenchymal and periodontal ligament stem cells in 3D culture^7^ and of human tendon stem cells^8^, and inhibits mineral deposition by periodontal ligament cells.^9^ In dental pulp cells, the evidence is also context-dependent: PGE2 transiently increased IBSP and BMP2 expression in the murine OD-21 line and inhibited it at 24 h^10^, while in human dental pulp cells PGE2 acts mainly through EP2, stimulating cAMP production through adenylate cyclase, phospholipase C and intracellular calcium release.^11^

The anabolic effect of PGE2 on bone is mediated mainly by EP4. PGE2-induced bone formation does not occur in EP4-deficient mice, and an EP4-selective agonist, but not agonists of the other subtypes, reproduces it^12^; in rats, EP4 blockade suppresses the PGE2-induced increase in trabecular bone.^13^ Rivenprost (ONO-4819) is a selective EP4 agonist.^14^ In rats it increased bone mineral density and cortical bone formation, additively with mechanical loading^15^, and improved the fixation of hydroxyapatite-coated implants in an osteoporosis model.^16^ In murine C3H10T1/2 mesenchymal cells it promoted osteoblastic and inhibited adipogenic differentiation^17^, and it accelerated BMP-induced osteoblastic differentiation.^18^

The effect of Rivenprost on hDPSCs has not been characterized, compared with that of the endogenous ligand PGE2, or tested in cells cultured on collagen membranes, a biomaterial routinely used in guided bone regeneration. The aim of this study was to evaluate the effect of Rivenprost on the proliferation and osteoblastic differentiation of hDPSCs cultured in a monolayer and on a porcine pericardium collagen membrane and to compare it with that of PGE2. We hypothesized that selective EP4 activation with Rivenprost would promote the osteoblastic differentiation of hDPSCs to a greater extent than PGE2, and that this effect would be maintained in cells cultured on the collagen membrane.

## Methodology

### Study design and ethics

This was an in vitro experimental study. Dental pulp was obtained from healthy premolars extracted for orthodontic reasons from donors aged 18– 20 years. The study was conducted in accordance with the Declaration of Helsinki and was approved by the Ethics Committee of the Universidad Nacional de Colombia, Bogotá, Colombia (Act 16-25, session of October 24, 2025). All donors provided written informed consent.

### Isolation, culture and characterization of hDPSCs

Cells were isolated as described by Gronthos et al.^2^ with modifications by Baldión et al..^19^ Teeth were decontaminated in 5% sodium hypochlorite and sectioned, and the pulp was digested with collagenase (3 mg/mL; Sigma-Aldrich, St. Louis, MO, USA) and dispase (4 mg/mL; Gibco, Thermo Fisher Scientific, Waltham, MA, USA) for 16 h at 37 °C and 5% CO2. Cells were grown in low-glucose Dulbecco’s modified Eagle’s medium (DMEM; HyClone, Logan, UT, USA) with 10% fetal bovine serum (FBS) and 1% antibiotic-antimycotic, and subcultured with 0.25% trypsin–0.5 mM EDTA at 80% confluence. Surface markers were analyzed using the MSC Phenotyping Kit (Miltenyi Biotec, Bergisch Gladbach, Germany; CD73, CD90, CD105, and CD14, CD20, CD34, and CD45 with isotype controls) on a FACSCalibur flow cytometer (BD Biosciences, San Jose, CA, USA), according to the minimal criteria for mesenchymal stromal cells.^20^

### Compounds

PGE2 (Tocris Bioscience, Bristol, UK) was dissolved in DMSO to 50 mM. Rivenprost (ONO-4819; Cayman Chemical, Ann Arbor, MI, USA; item 13618; purity ≥98%) was supplied at 1 mg/mL in methyl acetate; the solvent was evaporated under a gentle nitrogen stream, and the compound was dissolved in absolute ethanol to 500 µM, aliquoted, and stored at −20 °C. Working solutions were prepared by serial 10-fold dilution in complete medium.

### Cytotoxicity (CC50)

hDPSCs were seeded in 24-well plates (1,000 cells/well, 300 µL) and exposed for 7 days to serial dilutions of PGE2 (up to 2 mM) and Rivenprost (up to 20 µM) with four replicates per concentration and vehicle controls (DMSO, ethanol and bovine serum albumin). The cell number was estimated using resazurin and interpolated in a calibration curve of 1,000–8,000 cells/well. Data were fitted to a sigmoidal dose–response model using non-linear regression (GraphPad Prism 11, San Diego, CA, USA), and the CC50 was reported with its 95% confidence interval.

### Experimental groups

hDPSCs (30,000 cells/well, 24-well plates) were cultured in a monolayer or on 0.5 cm2 pieces of a native porcine pericardium collagen membrane (Jason membrane; botiss biomaterials, Zossen, Germany)^21^, hydrated in PBS for at least 24 h; on the membrane, cells were seeded at its center. Groups analyzed were: untreated control; osteoinduction medium (OIM; complete medium supplemented with dexamethasone, β-glycerophosphate and ascorbic acid) as positive control; Rivenprost 1 µM and 1 nM; and PGE2 1 µM and 1 nM, each in monolayer and on the membrane, for 3 and 7 days. Each experiment was performed in triplicate in two independent cultures.^22^

### Proliferation and morphology

Resazurin (4.4 µg/well) was incubated for 4 h at 37 °C, and fluorescence was measured at 535/595 nm (excitation/emission) using an Infinite M200 Pro reader (Tecan, Männedorf, Switzerland). Values were converted to cell number using a standard curve. Monolayer morphology was examined using phase-contrast microscopy (Zeiss, Oberkochen, Germany).

### Alkaline phosphatase activity

ALP was stained in monolayer with SIGMAFAST Fast Red TR/Naphthol AS-MX tablets (F4523; Sigma-Aldrich), 150 µL/well for 30 min. ALP activity was measured in live cells using 4-methylumbelliferyl phosphate (0.04 mM in 50 mM Tris-HCl, 1 mM MgCl2, pH 9.0–9.3; 500 µL/well, 30 min, at room temperature) at 360/449 nm. Cells, including the membrane, were then lysed in RIPA buffer, and activity was normalized to total protein measured using a bicinchoninic acid assay (ChemCruz, Santa Cruz Biotechnology, Dallas, TX, USA) in an NP80 nanophotometer (Implen, Munich, Germany).

### Mineralization

Calcium nodule formation was assessed by alizarin red staining according to the protocol of Gregory et al.^23^, with modifications by Baldión et al..^19^ Cells were fixed with 4% paraformaldehyde for 1 h at room temperature and washed with PBS. Then, 300 µL of 4% alizarin red in deionized water was added per well for 30 min at room temperature with plate shaking, followed by two 5-min washes with distilled water under shaking. For quantification, the bound dye was dissolved by washing the wells again with PBS under shaking for 15 min, and the absorbance of the collected solution was read at 545 nm in an Infinite M200 Pro spectrophotometer. Because the collagen membranes completely absorbed the dye, which prevented its quantification, alizarin red staining was performed only in monolayer cultures. For von Kossa staining, cells were incubated with 5% silver nitrate (Sigma-Aldrich) for 30 min in the dark, exposed to UV light for 1 h, treated with 5% sodium thiosulfate for 5 min, and counterstained with 0.1% eosin; this staining was also performed only in monolayer.

### RT-qPCR

Total RNA was extracted at 3 and 7 days using the Quick-RNA MicroPrep kit (Zymo Research, Irvine, CA, USA) and reverse-transcribed with the ProtoScript II First Strand cDNA Synthesis Kit (New England Biolabs, Ipswich, MA, USA) using random primers (65 °C 5 min; 25 °C 5 min; 42 °C 1 h). RUNX2, osteocalcin (OCN), osterix (OSX), osteopontin (OPN), and type I collagen (COL I) were amplified with the Luna Universal qPCR Master Mix (New England Biolabs) in a CFX96 system (Bio-Rad, Hercules, CA, USA): 95 °C for 3 min and 50 cycles of 95 °C 10 s, 60 °C 30 s and 72 °C 20 s, followed by a melting step (primers in Table 1). Each sample was run in duplicate. Amplification efficiencies were calculated using LinRegPCR^24^, and expression was calculated by efficiency-corrected relative quantification^25^ and normalized to glyceraldehyde-3-phosphate dehydrogenase (GAPDH). Changes greater than 2-fold were considered biologically relevant.

**Table 1:**
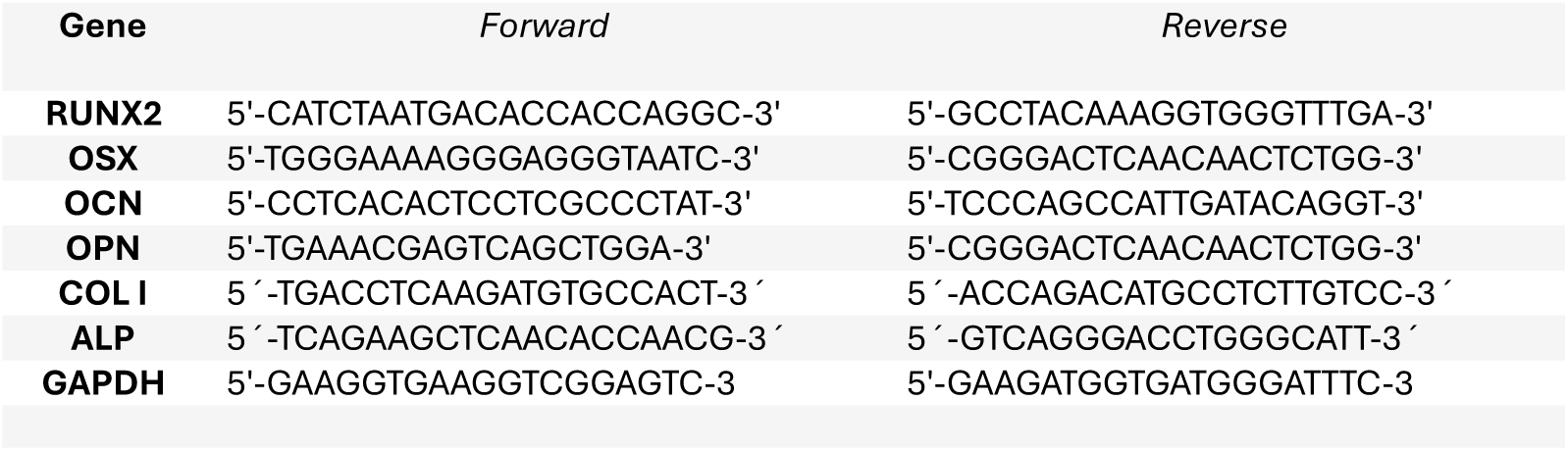
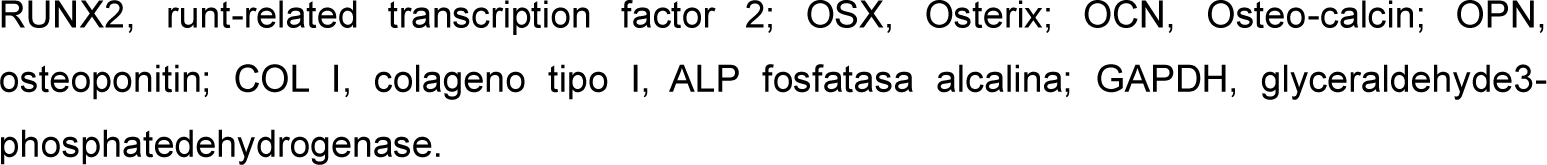
Primers used for RT-qPCR.

### Immunofluorescence

hDPSCs were grown on coverslips for 7 days as an untreated control, with OIM, or with Rivenprost or PGE2 at 1 nM. Cells were fixed with 4% paraformaldehyde for 1 h, quenched with 50 mM ammonium chloride for 30 min, permeabilized with 0.3% Triton X-100 for 30 min, and blocked with 10% goat serum for 1 h. Primary antibodies (Invitrogen, Carlsbad, CA, USA) were rabbit polyclonal anti-RUNX2 (PA5-86506), mouse monoclonal anti-osteocalcin (clone OC4-30, MA1-20786), rabbit recombinant monoclonal anti-SP7/osterix (clone PSH07-29, MA5-62409), and rabbit polyclonal anti-IBSP (PA5-114915), diluted 1:200 in PBS with Triton X-100 and 5% goat serum and incubated overnight at 4 °C. Bound antibodies were detected using the corresponding Alexa Fluor 594-conjugated secondary antibody (1:200, 1 h, room temperature, in the dark). Nuclei were counterstained with DAPI (1:500, 30 min), and coverslips were mounted in Vectashield (Vector Laboratories, Newark, CA, USA) and examined in an Axio Imager A2 microscope with an X-Cite 120Q light source and ZEN 2012 software (Zeiss).

### Western blot

Lysates from treated and untreated cells were prepared in RIPA buffer, quantified by bicinchoninic acid assay (Pierce BCA Protein Assay Kit; Thermo Fisher Scientific, Rockford, IL, USA), and diluted in Laemmli sample buffer. A total of 30 µg of protein was resolved on 10% SDS–PAGE gels at 120 V for 1.3 h and transferred to nitrocellulose membranes at 1.6 A for 3 h. Membranes were blocked with 1% BSA in 0.1% TBST and incubated overnight at 4 °C with the anti-RUNX2 primary antibody described above (PA5-86506). After washing, membranes were incubated with HRP-conjugated anti-rabbit secondary antibody (SeraCare KPL, Milford, MA, USA) for 1 h at room temperature. Signals were detected with SuperSignal West Pico chemiluminescent substrate (Thermo Fisher Scientific) and imaged and analyzed with a ChemiDoc system and Image Lab software (Bio-Rad).

### Scanning electron microscopy (SEM)

Membranes with cells from all six groups were collected at 7 days, fixed with 4% paraformaldehyde, dehydrated in graded ethanol (four 15-min steps and three 15-min changes of 100% ethanol), dried with hexamethyldisilazane, and sputter-coated with gold–palladium. Both faces of each membrane were imaged using a Vega TESCAN microscope (Tescan, Brno, Czech Republic) at 15 kV and 500× to 5000×. An unseeded membrane was imaged as a substrate reference.

### Statistical analysis

Data are presented as the mean ± standard deviation of two independent cultures with three replicates per condition. Normally distributed data were compared using Student’s t-test or one-way ANOVA followed by Tukey’s post hoc test, and non-normally distributed data were compared using the Mann–Whitney U test. Analyses were performed in SPSS 21.0 (IBM, Armonk, NY, USA), with p < 0.05 considered significant.

### Use of artificial intelligence

During the preparation of this manuscript, the authors used ChatGPT (OpenAI, San Francisco, CA, USA) for improving the readability and language of the text. The graphical abstract was created with BioRender (BioRender.com, Toronto, ON, Canada) and ChatGPT (OpenAI), which were used to generate and assemble its illustrations; all illustrations were reviewed by the authors for scientific accuracy. After using these tools, the authors reviewed and edited the content as needed and take full responsibility for the content of the publication.

## Results

### hDPSC characterization

More than 95% of the cells expressed CD73, CD90, and CD105, and fewer than 2% expressed CD14, CD20, CD34, or CD45; the cultures showed a spindle-shaped, fibroblast-like morphology (Fig. 1).

**Figure 1:**
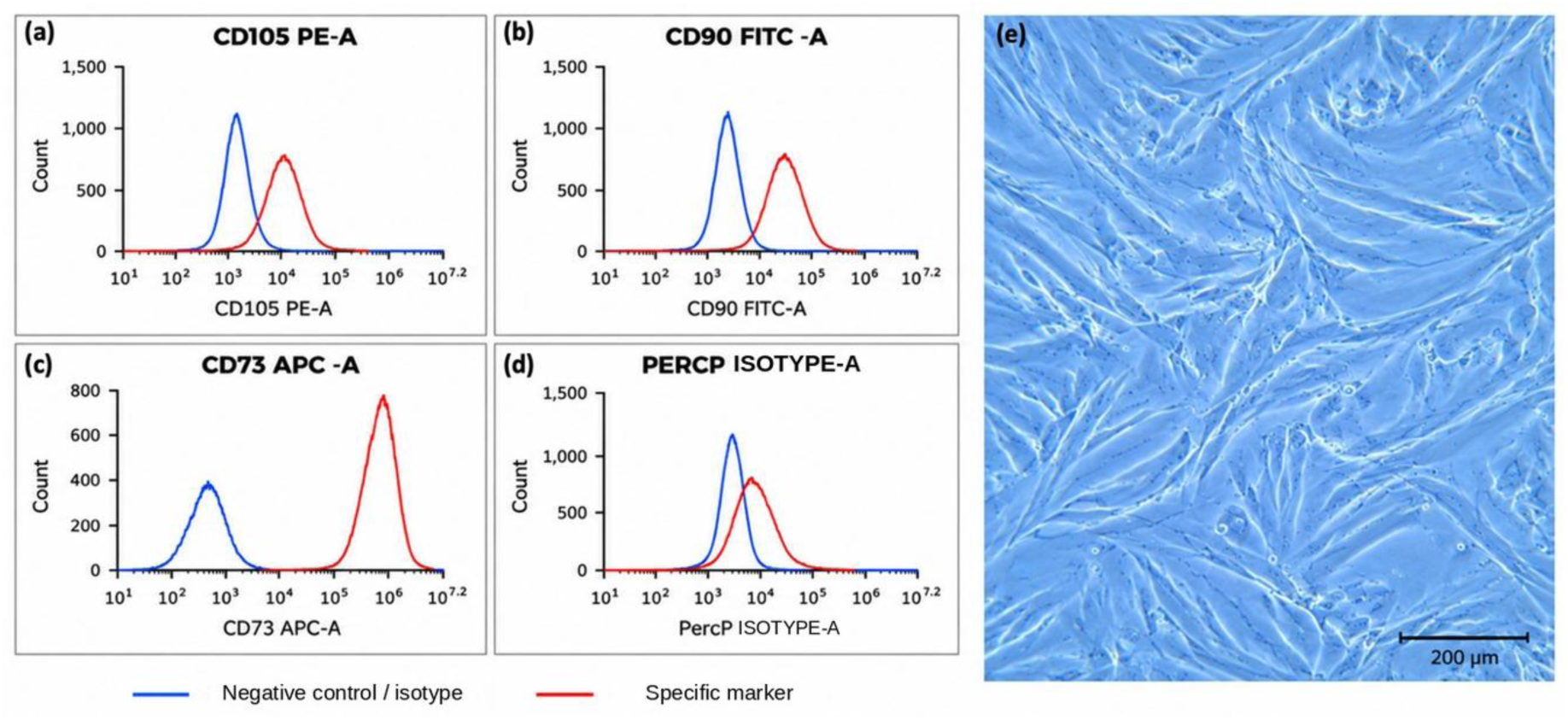
Characterization of hDPSCs. (a–d) Flow cytometry histograms of CD105 (PE), CD90 (FITC), CD73 (APC) and the negative marker cocktail (PerCP; CD14, CD20, CD34 and CD45); blue, isotype control; red, specific marker. (e) Phase-contrast image of hDPSCs in culture. Scale bar = 200 µm. hDPSCs, human dental pulp stem cells.

### Cytotoxicity, proliferation, and morphology

Both compounds reduced cell number in a concentration-dependent manner (Fig. 2). The CC50 was 1.6 mM for PGE2 (95% CI) and 25 µM for Rivenprost (95% CI). In the monolayer, Rivenprost and PGE2 at both concentrations increased cell number on day 3 compared with the control (p < 0.05), with no differences on day 7 (Fig. 2). On the membrane, OIM reduced cell number compared with the control on day 3, and both PGE2 concentrations increased it compared with OIM. At day 7, all treated groups, including OIM, had fewer cells than the control, with the largest reduction for Rivenprost 1 nM. Treated cells in monolayer adopted a more polygonal and triangular shape than the spindle-shaped control cells (Fig. 2).

**Figure 2:**
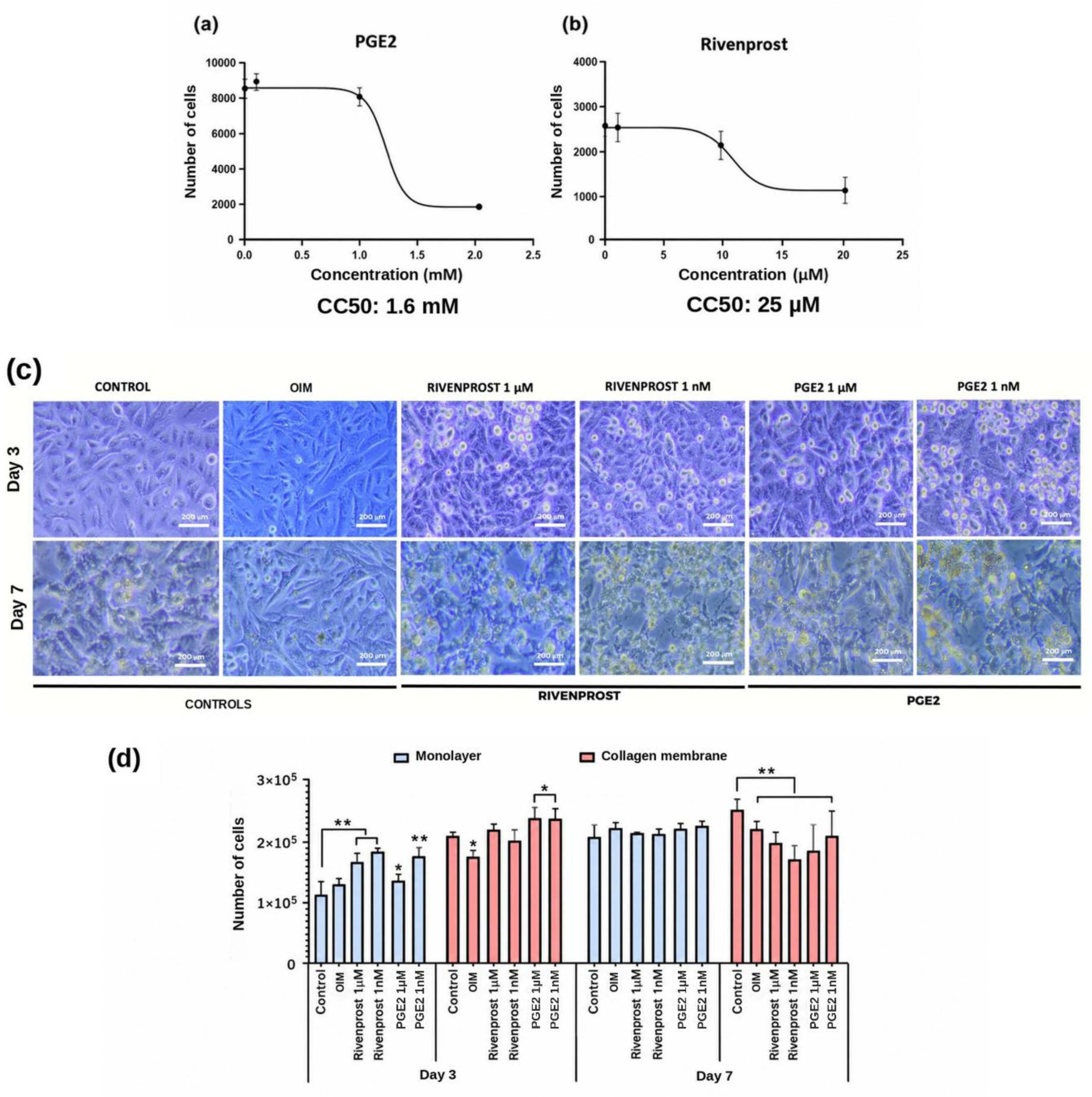
Cytotoxicity, morphology and proliferation of hDPSCs. (a, b) Dose–response curves used to calculate the 50% cytotoxic concentration (CC50) of PGE2 and Rivenprost after 7 days treatment. (c) Phase-contrast morphology of hDPSCs in monolayer after 3 and 7 days with OIM, Rivenprost (1 µM, 1 nM) or PGE2 (1 µM, 1 nM). Scale bars = 200 µm. (d) Number of hDPSCs in monolayer and on the collagen membrane after 3 and 7 days. Mean ± SD; * p < 0.05, ** p < 0.01. hDPSCs, human dental pulp stem cells; OIM, osteoinduction medium; PGE2, prostaglandin E2; SD, standard deviation.

Alkaline phosphatase (ALP) activity. ALP staining appeared as red-to-purple foci around cell aggregates. At day 3, the most intense and numerous foci were seen with OIM and both Rivenprost concentrations, and smaller foci with PGE2; at day 7 staining was weaker in all groups (Fig. 3d). Quantitatively, ALP activity was higher at day 3 than at day 7 (Fig. 3e). At day 3 in monolayer, Rivenprost 1 µM reached values similar to OIM (both p < 0.01 vs. control), Rivenprost 1 nM and PGE2 1 µM also exceeded the control (p < 0.05), and PGE2 1 nM did not. On the membrane at day 3, all treatments exceeded the control, and the highest activity was found with Rivenprost 1 nM. At day 7, differences were smaller and more variable: in monolayer only Rivenprost 1 nM exceeded the control (p < 0.05), whereas on the membrane all groups did.

**Figure 3:**
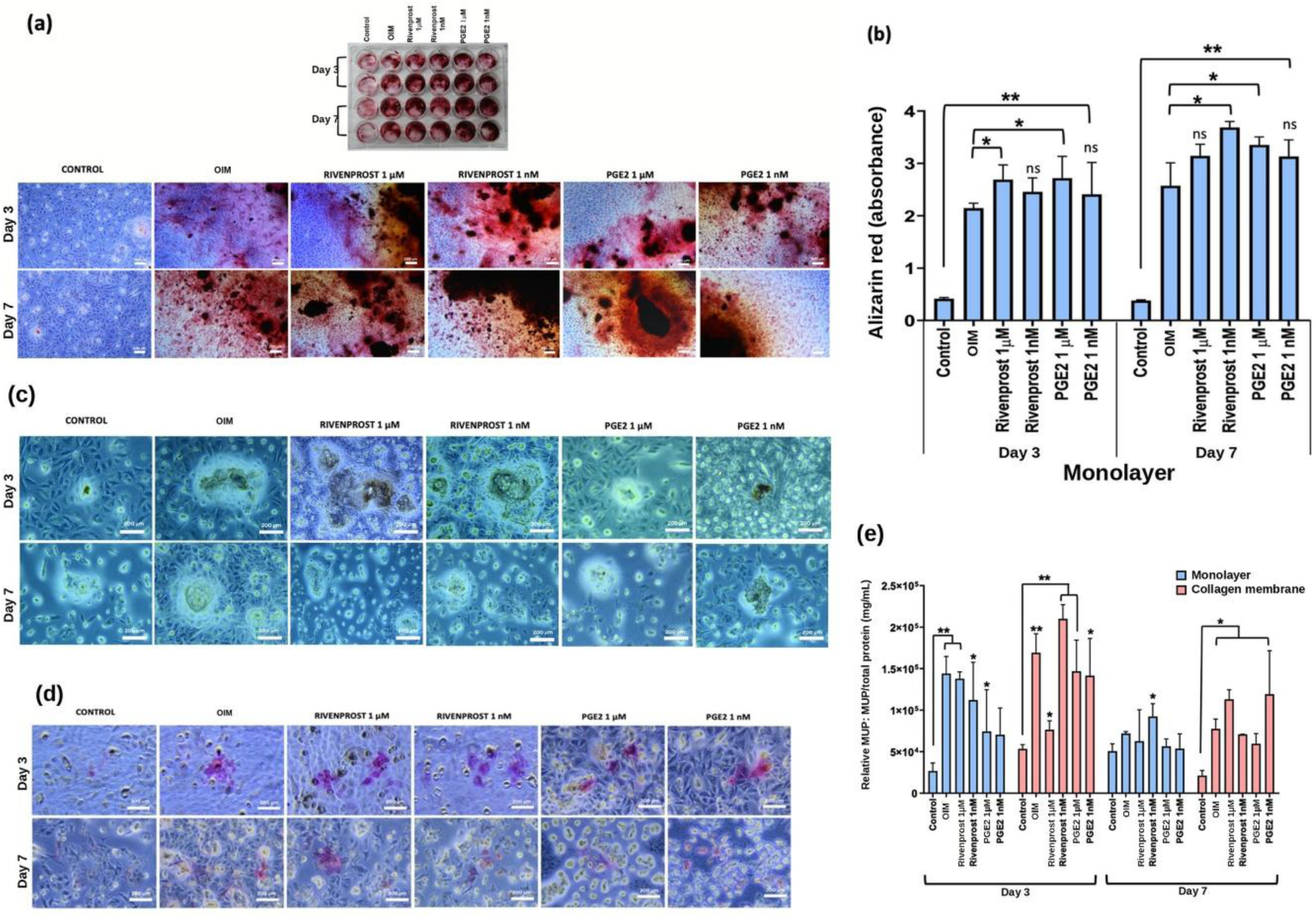
Alkaline phosphatase activity and mineralization of hDPSCs treated with osteoinduction medium (OIM), Rivenprost (1 µM, 1 nM) or PGE2 (1 µM, 1 nM) for 3 and 7 days. (a) Alizarin red staining in monolayer. (b) Absorbance of extracted alizarin red. (c) Von Kossa staining in monolayer; deposits appear dark brown to black. (d) ALP staining (Fast Red TR/Naphthol AS-MX) in cell monolayers. (e) ALP activity measured with 4-methylumbelliferyl phosphate and normalized to total protein in each well, in monolayer and on the collagen membrane. Mean ± SD; * p < 0.05, ** p < 0.01 vs. control. Scale bars = 200 µm. ALP, alkaline phosphatase; hDPSCs, human dental pulp stem cells; MUP, 4-methylumbelliferyl phosphate; PGE2, prostaglandin E2; SD, standard deviation.

### Mineralization

All treatments increased alizarin red staining compared to the control at days 3 and 7 days (p < 0.01). Optical density rose from approximately 0.4 in the control to 2.1–2.7 at day 3 and 2.6–3.7 at day 7 in the treated groups (Fig. 3a, b). Compared with OIM, staining was higher with Rivenprost 1 µM at day 3, Rivenprost 1 nM at day 7, and PGE2 1 µM at both times. With von Kossa staining, at day 3, the largest and most numerous dark aggregates were seen with Rivenprost 1 µM, followed by Rivenprost 1 nM and OIM, whereas PGE2 produced few or no clear deposits. At day 7, the treated groups showed granular nodular aggregates and lower cell density, and the control showed no visible deposits (Fig. 3c).

### Gene expression

At day 3 in the monolayer, RUNX2 transcripts increased only with Rivenprost 1 µM (14-fold) (Fig. 4). At day 7 in the monolayer, Rivenprost at both concentrations increased RUNX2 more than 150-fold, compared with approximately 3–4-fold with OIM and PGE2. On the membrane, RUNX2 increased with Rivenprost 1 µM (approximately 26-fold) and OIM (approximately 9-fold). OCN showed the largest changes. In the monolayer at day 3, it increased with Rivenprost 1 nM and PGE2 1 µM (approximately 150- and 175-fold); at day 7, it reached approximately 200-fold with Rivenprost 1 nM, compared with 12–42-fold with the other treatments. On the membrane, OCN increased at day 3 with Rivenprost 1 nM (approximately 235-fold) and OIM (approximately 130-fold), and at day 7, all groups reached similar values (80–125-fold). OSX responded mainly to OIM: at day 7 in the monolayer, it increased approximately 200-fold with OIM and 35–40-fold with Rivenprost, without changes after the treatment with PGE2; on the membrane, it increased with PGE2 1 nM (approximately 60-fold) and Rivenprost 1 nM (approximately 15-fold). OPN changes were modest (at most, approximately 8-fold). COL I did not change in monolayer and increased on the membrane with Rivenprost 1 nM at days 3 and 7 (about 50- and 28-fold).

**Figure 4:**
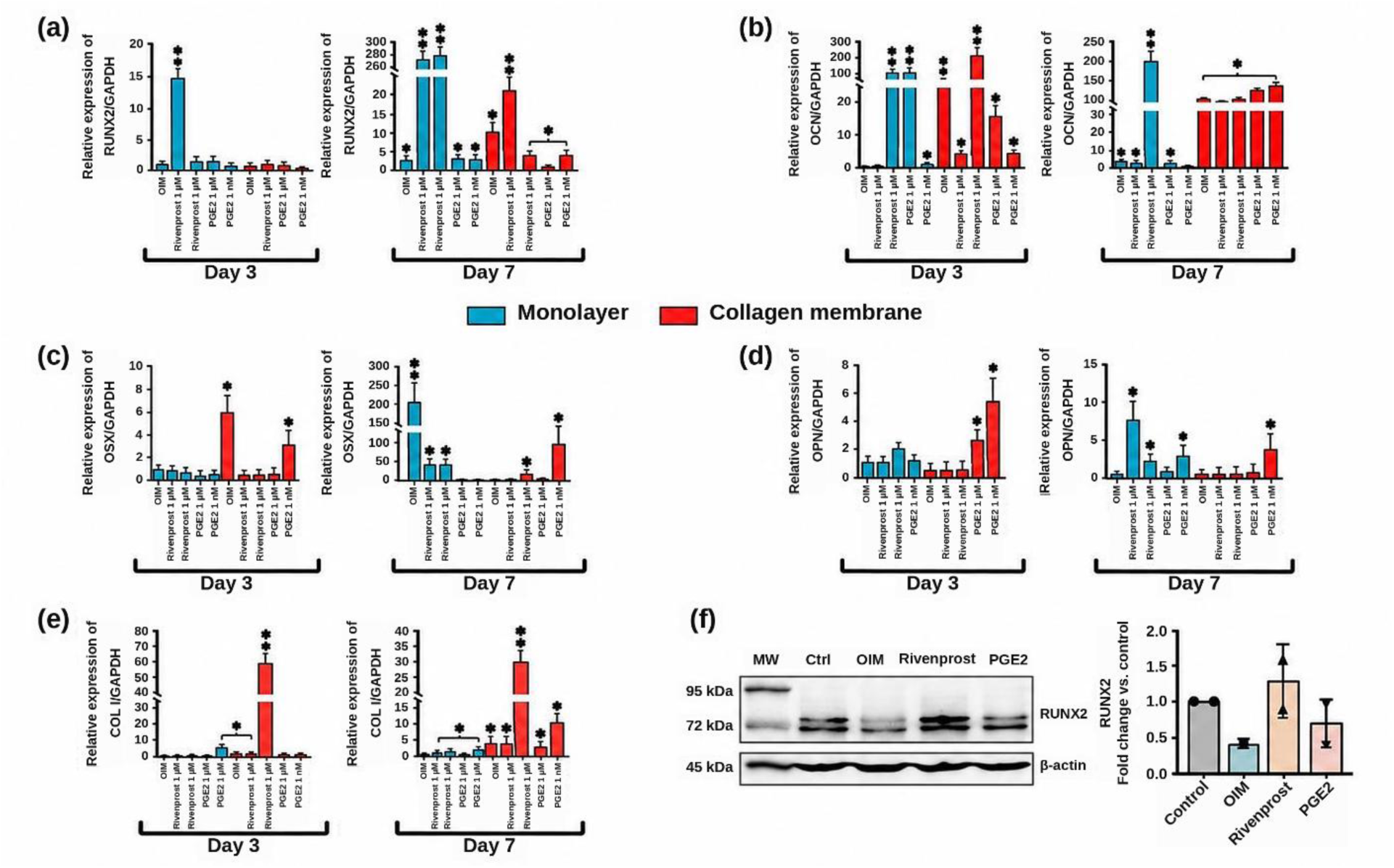
Relative expression of mRNA for differentiation genes in hDPSCs after 3 and 7 days of treatment, normalized to GAPDH and expressed as fold change relative to the untreated cells control (value 1, not shown). (a) RUNX2 transcription factor, (b) Osteocalcin, (c) Osterix transcription factor, (d) Osteopontin, (e) Collagen Type I. Blue bars: cells cultured in monolayer; red bars: cells seeded on collagen membrane. In panels with a broken Y axis, bars exceeding the lower segment are shown in the upper segment. Mean ± SD; one-way ANOVA with Tukey’s test within each time point, * p < 0.05, ** p < 0.01; brackets indicate the groups compared. (f) RUNX2 protein levels detected in monolayer cultured cells under different treatments. The 70-76 kDa RUNX2 band was normalized to β-actin and expressed as fold change relative to the control of the same experiment. Bars show the mean of two different experiments.

### Protein expression

RUNX2, OCN, OSX, and IBSP were detected in all groups, including the control, and differences were in intensity and distribution rather than presence (Fig. 5). RUNX2 staining was granular and faint in the control and more intense and homogeneous, overlapping the nuclei, with OIM and Rivenprost 1 nM. OCN staining was cytoplasmic and perinuclear and more intense with OIM, Rivenprost and PGE2 than in the control. OSX showed diffuse cytoplasmic staining of similar intensity in all groups, and IBSP showed intense cytoplasmic staining without clear differences. Western blot analysis revealed RUNX2-immunoreactive bands appearing as a doublet at approximately 72 kDa under all experimental conditions. Densitometric analysis, normalized to β-actin and expressed relative to the untreated control, showed that Rivenprost increased RUNX2 protein levels approximately 1.4-fold, whereas OIM and PGE₂ reduced them to approximately 0.4- and 0.7-fold, respectively (Figure 6f).

**Figure 5:**
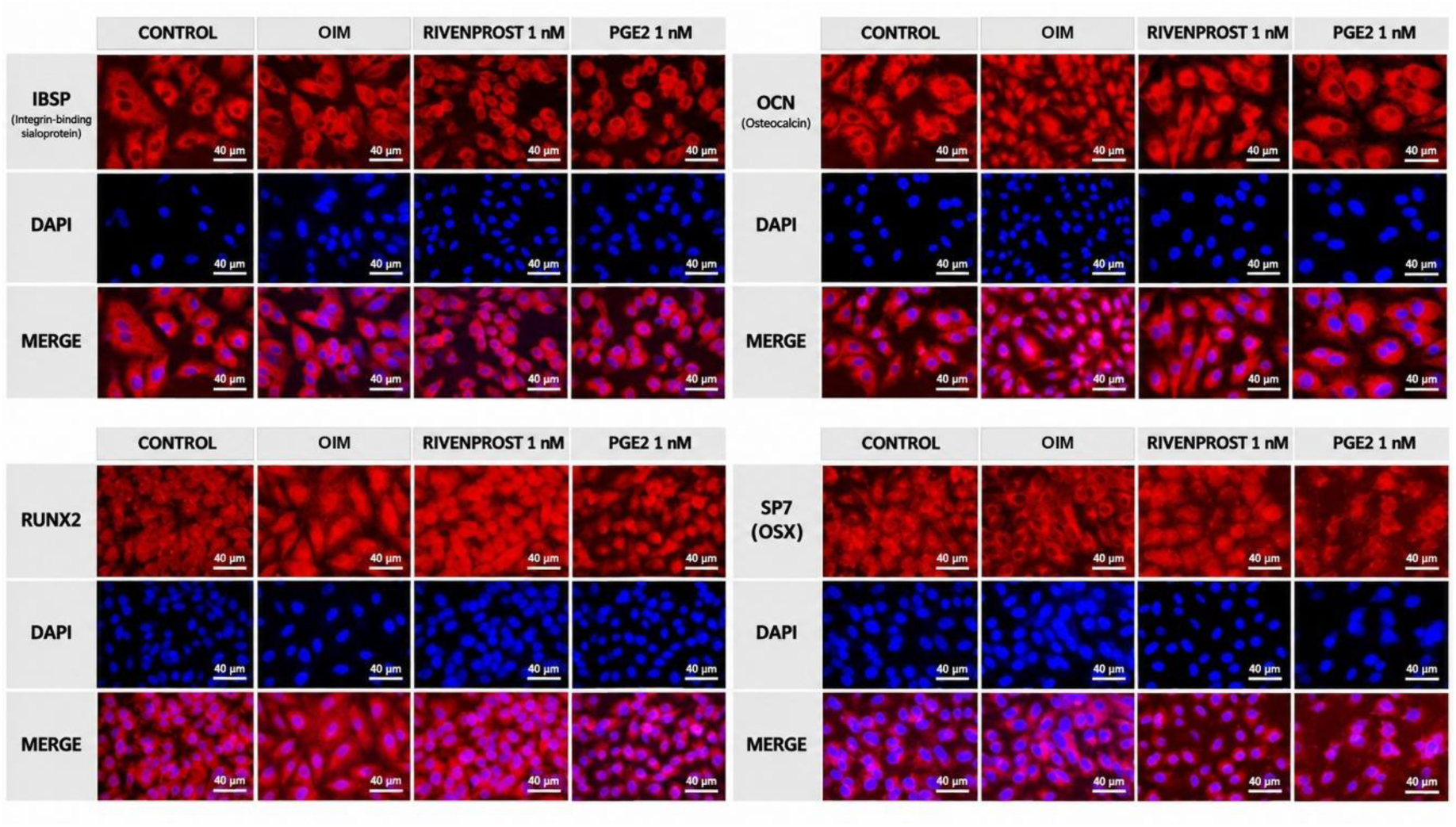
Immunofluorescence of RUNX2, OCN, OSX (SP7) and IBSP in hDPSCs after 7 days: untreated control, OIM, Rivenprost 1 nM and PGE2 1 nM. Protein signal in red (Alexa Fluor 594), nuclei in blue (DAPI) and merged image. Scale bars = 40 µm. DAPI, 4′,6-diamidino-2-phenylindole; IBSP, integrin-binding sialoprotein; OCN, osteocalcin; OIM, osteoinduction medium; OSX, osterix.

**Figure 6:**
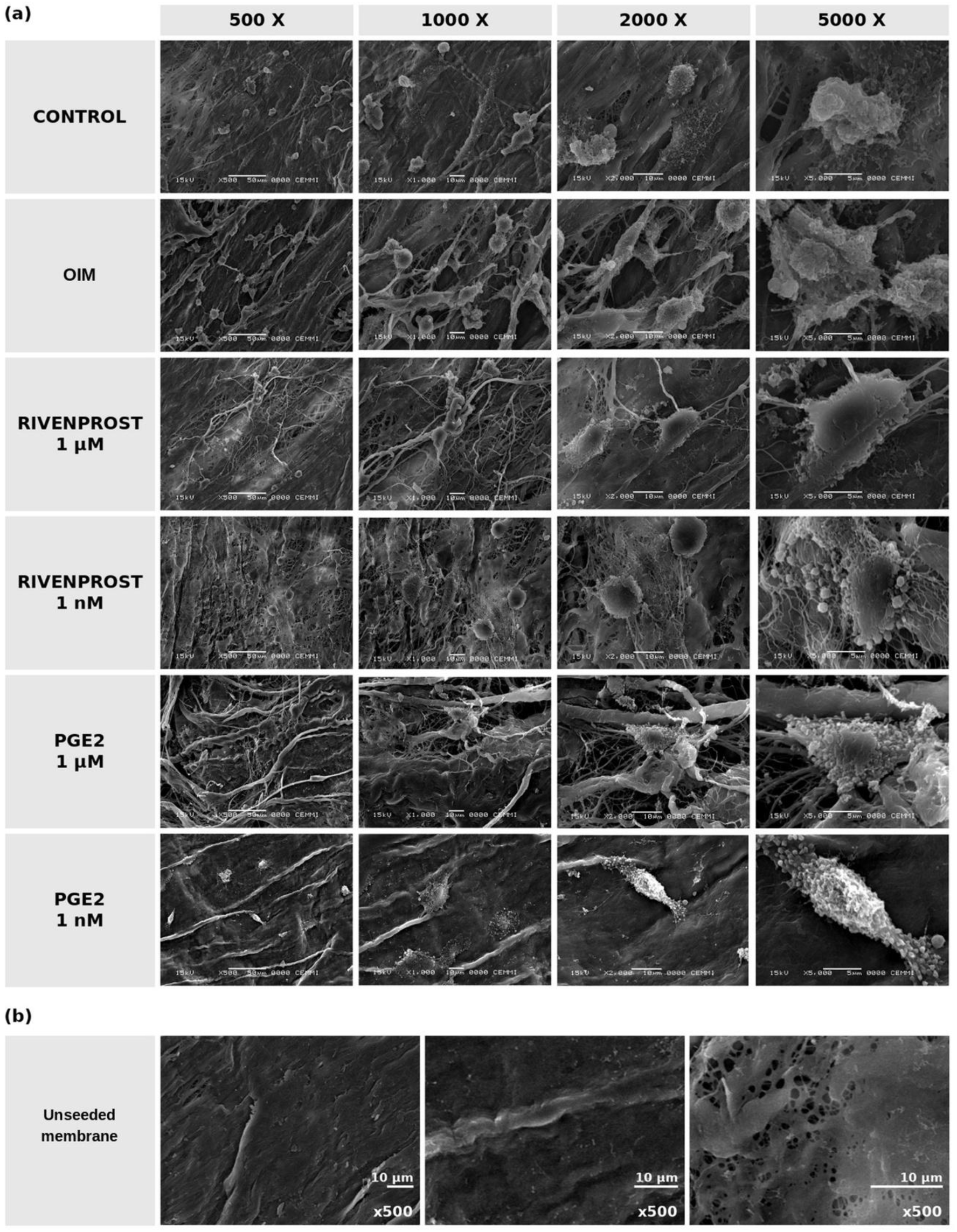
Scanning electron micrographs of hDPSCs on the collagen membrane after 7 days. (a) Control, OIM, Rivenprost 1 µM and 1 nM, and PGE2 1 µM and 1 nM at 500×, 1000×, 2000× and 5000×. (b) Unseeded, untreated membrane at 500× as substrate reference. 15 kV. OIM, osteoinduction medium; PGE2, prostaglandin E2.

### Morphological characterization of cells cultured on collagen membranes

Figure 7 shows the morphology of cells adhering to collagen membranes under different experimental conditions. Control cells exhibited a compact, rounded morphology with few filopodia. Following OIM treatment, elongated cells with rough surfaces and filopodial extensions connecting membrane fibers and neighboring cells were observed on a dense fibrillar network. Cells treated with 1 µM Rivenprost exhibited an ovoid, spread morphology, with long, thin, dendrite-like filopodia anchored to the membrane fibers. At 1 nM Rivenprost, cells displayed fine filopodial extensions and were surrounded by numerous globular structures approximately 1 µm in diameter. Treatment with 1 µM PGE2 resulted in the appearance of similarly sized globular structures covering the cell body, whereas cells treated with 1 nM PGE2 exhibited an elongated morphology characterized by numerous rounded and ovoid bleb-like protrusions on their surfaces.

## Discussion

In this study, the selective EP4 agonist Rivenprost increased ALP activity, mineralization, and the expression of RUNX2 and OCN in hDPSCs at concentrations far below those that reduced viability. These findings agree with the anabolic effect of EP4 signaling in bone^12,15^ and extend it to human dental pulp stem cells. The closest precedent is the study by Ninomiya et al.^17^, in which ONO-4819 (1 nM–1 µM) increased ALP activity and osterix expression in murine C3H10T1/2 cells. Our results agree in concentration range and direction of effect but were obtained in primary human cells, including mineralization and later markers, and compare the agonist with PGE2 and a clinically used biomaterial.

In the monolayer, Rivenprost and PGE2, but not OIM, transiently increased cell number at day 3, which suggests an effect of EP ligands on early expansion rather than of OIM. On the membrane, cell number at day 7 was lower in all treated groups, including OIM, which is compatible with a shift from proliferation to differentiation that depends on the substrate. The more polygonal shape of treated cells is consistent with a transition from a fibroblast-like to an osteoblast-like phenotype.

Alizarin red and von Kossa detect different components and were read differently: alizarin red binds calcium and was quantified over the entire well, whereas von Kossa mainly reveals phosphate and was assessed in selected fields. This explains why PGE2 1 µM showed high alizarin red absorbance but few von Kossa deposits, and why alizarin red absorbance kept increasing at day 7, while von Kossa staining and cell density decreased. Both techniques indicated that the treatments favored mineral deposition. ALP activity, an early marker, was higher at day 3 than at day 7; because no earlier time point was evaluated, its peak may have occurred before day 3.

The response was not proportional to concentration: on the membrane, ALP activity was higher with 1 nM than with 1 µM Rivenprost, and OCN in monolayer responded more to 1 nM. Loss of selectivity is one possible explanation: the inhibition constant of Rivenprost is 0.7 nM for EP4 but 56 nM for EP3 and 620 nM for EP2.^26^ Therefore, at 1 µM, Rivenprost may also occupy EP3, which can lower cAMP and EP2. With only two concentrations, this hypothesis requires intermediate concentrations, selective antagonists, and the EP receptor expression profile of hDPSCs to be tested.

Rivenprost increased RUNX2 and OCN more than PGE2 and OIM did in a monolayer at day 7. This agrees with the role of EP4 in PGE2-induced bone formation^12^ and with the increase in RUNX2- and osterix-positive osteoblasts induced by ONO-4819 in vivo.^17^ In dental pulp cells, the effect of PGE2 on mineralization genes was transient in the murine OD-21 line^10^, and in human pulp cells PGE2 signals mainly through EP2^11^; the response of these cells to selective EP4 activation had therefore not been explored. The very large OCN fold changes start from a low basal expression (Ct about 33 in the control), which can magnify small differences in mRNA. In contrast, OSX responded mainly to OIM and much less to Rivenprost, and not at all to PGE2 in monolayer. Because osterix acts downstream of RUNX2 and is required for osteoblast differentiation^27^, a strong RUNX2 induction would be expected to increase OSX. The induction of OCN without a matching increase in OSX suggests that, in this model, EP signaling may induce OCN through the direct action of RUNX2 on the osteocalcin promoter^28^, while the RUNX2–OSX axis is driven mainly by the components of OIM. This interpretation remains a hypothesis that requires OSX inhibition or quantitative protein data. The RUNX2 doublet observed at approximately 72 kDa in Western blot, may reflect differential phosphorylation, given the abundance of serine and threonine residues in its PST domain. The higher RUNX2 protein levels observed with Rivenprost may result from differences in intracellular signaling, as selective EP4 receptor activation engages the cAMP/PKA and ERK1/2 pathways, whereas PGE₂ activates multiple EP receptor subtypes and OIM acts through distinct osteogenic mechanisms. These differences may influence RUNX2 phosphorylation, protein stability, and transcriptional activity.

Immunofluorescence agreed with qPCR for RUNX2 and OCN. RUNX2 staining and western blot detection was more intense and nuclear with Rivenprost 1 nM, the expected location for a transcription factor. OSX, in contrast, showed diffuse cytoplasmic staining of similar intensity in all groups, without the nuclear location expected for this protein; this agrees with the limited OSX response at the mRNA level, but immunofluorescence was qualitative and was performed only at 1 nM and 7 days.

Compared with PGE2, Rivenprost produced equal or greater RUNX2 and OCN expression at equimolar concentrations and comparable mineralization. PGE2 acts on all four EP subtypes with similar affinity^4^; therefore, EP3-mediated inhibition of cAMP could partly offset EP4 signaling, whereas a selective agonist avoids it. These results are compatible with selective EP4 activation being sufficient to reproduce the osteogenic response to PGE2. The higher OSX and OPN values with PGE2 on the membrane may reflect the contribution of other subtypes, such as EP2, which our design cannot distinguish.

On scanning electron microscopy, Rivenprost-treated cells showed long dendrite-like filopodia anchored to the membrane fibers. Mineralizing MC3T3-E1 osteoblast cultures showed a comparable surface with numerous filopodia, blebs, and membrane projections.^29^ The bleb-like protrusions seen with PGE2 1 nM cannot be interpreted as a sign of cell death because blebbing also occurs during migration and in response to reduced adhesion^30^, and 1 nM is far below the PGE2 CC50. The globular structures of about 1 µm seen with Rivenprost 1 nM and PGE2 could not be identified by morphology alone; in MC3T3-E1 cultures, mineral globules were identified only by their calcium and phosphorus content on X-ray microanalysis.^29^

Rivenprost 1 nM produced the highest ALP activity and the largest increase in COL I on the membrane, whereas RUNX2 induction and cell number were lower than in the monolayer, and OCN was high with all treatments. The membrane groups were normalized to the untreated monolayer control, so the effects of the substrate and treatments could not be fully separated. In vivo, ONO-4819 enhanced the osteoconductivity of hydroxyapatite implants^16^ and BMP-induced bone formation when delivered locally^18^, which supports testing collagen membranes as local carriers.

Several methodological considerations should be taken into account when interpreting the findings of this study. The experiments were conducted using two independent cultures and two selected concentrations, with gene expression normalized to a single reference gene. Von Kossa and ALP staining, immunofluorescence, and SEM provided qualitative evidence of cellular and morphological changes. Future studies incorporating quantitative analyses, additional biological replicates, a broader concentration range, and multiple reference genes would further strengthen these observations. Although the osteocalcin antibody has not been specifically validated for immunofluorescence by the manufacturer, the observed staining patterns provide preliminary evidence that warrants further validation. Additional characterization of the globular structures and the use of a selective EP4 antagonist would also contribute to a more comprehensive understanding of their composition and the molecular mechanisms underlying the observed effects.

## Conclusion

Rivenprost (ONO-4819) promoted osteoblastic differentiation markers in hDPSCs – ALP activity, mineralization, and RUNX2 and OCN expression – at non-cytotoxic concentrations as low as 1 nM. In monolayer, its effect on RUNX2 and OCN exceeded that of PGE2 and OIM, whereas OSX responded mainly to OIM, and mineralization was comparable to that of PGE2. The collagen membrane supported cell adhesion, where Rivenprost 1 nM produced the highest ALP activity and type I collagen expression. These findings support Rivenprost as a candidate for regenerative strategies that combine dental pulp stem cells and biomaterials.

## Declarations

### Data availability

The datasets generated during and/or analyzed during the current study are available from the corresponding author on reasonable request.

